# 3D Spatial Biology via Reference-Free Coordinate Transforms

**DOI:** 10.64898/2026.12.14.774000

**Authors:** Ludvig Bergenstråhle, Markus Ekvall, Enikő Lázár, Emma Lundberg, Joakim Lundeberg

## Abstract

Experimental assays are often limited to thin tissue sections, requiring registration for 3D analysis. However, without suitable references, existing methods suffer from error propagation and fail to reconstruct curved structures, known as the z-shift problem. Here, we propose *Reference-Free Coordinate Transforms* (RFCT) for 3D reconstruction and cross-modal alignment. RFCT introduces *morphometric registration*, a reference-free approach to resolve the z-shift problem using data-driven anatomical priors. Crucially, the anatomical prior can be learned directly from the sections being registered, eliminating the need for external reference data. On synthetically deformed brain MRI sections from 58 subjects, RFCT reduces mean target registration error by more than 36% and mean control point drift by more than 34% compared to competing methods. We further demonstrate its applicability to serial histology and spatial transcriptomics data.

---

The spatial organization of tissues is crucial for development, cell communication, and disease progression. Recent advances have enabled molecular profiling while preserving spatial context, offering new insights into tissue architecture and function.^1,2^ However, most technologies remain limited to thin tissue sections, providing only a partial view of the full tissue context. While direct 3D imaging techniques exist, they typically require complex workflows with lower throughput.^3,4^ A common alternative is to section tissues serially and reconstruct the original 3D volume by computationally aligning the data into a single coordinate frame, a process known as registration.^5^

A central challenge in 3D reconstruction is the so-called *z-shift* or banana problem, named after the difficulty of reconstructing curved features from planar sections; indeed, lateral shifts between sections cannot be uniquely determined without additional structural constraints, making the reconstruction problem inherently ill-posed.^6^ Such distortions corrupt the spatial relationships between measurements and can thereby lead to incorrect conclusions about the underlying biology.^7^ An established solution is to register the sections to an external 3D template, such as a pre-sectioning MRI scan or a reference atlas.^5,8,9^ However, templates introduce additional data requirements or restrict applicability to already well-characterized tissues with canonical morphology. Crucially, they are unavailable for many sample types, including tumors, developmental tissues, and non-model organisms. Furthermore, even when available, templates may be poorly adapted for the sample at hand or lack the anatomical detail needed to accurately guide the registration process.^10^

In the absence of a template, 3D reconstruction can also be performed by pairwise registration, where neighboring sections are aligned by letting one section serve as a reference for the other. The learned transformations are then chained across adjacent sections to reconstruct the full 3D volume. However, transformation chaining can lead to error accumulation, as registration errors propagate through the transformation chain. Minimizing error propagation in pairwise registration has been studied in prior work.^9,11,12^ More critically, pairwise objectives are designed to minimize variation along the z-axis, which biases them toward straightening curved structures and thereby limits their ability to adequately address the z-shift problem.

Here, we introduce *Reference-Free Coordinate Transforms* (RFCT; Fig. 1A). RFCT learns sectionwise diffeomorphisms—smooth, invertible transformations—by jointly optimizing a criterion defined on the aligned space, thereby eliminating reference bias and mitigating error propagation (Methods). Additionally, to faithfully reproduce 3D anatomy, we propose *morphometric registration*: a new class of reconstruction methods that optimizes the morphological fidelity of the reconstructed volume by evaluating it against an anatomical prior, a model of expected anatomy. Our approach builds on the observation that, assuming approximately isotropic local anatomy, arbitrarily oriented sections through a faithful reconstruction should exhibit morphological features similar to those observed in the original sections. Based on this principle, we design tomographic likelihood (TL), a morphometric objective for RFCT that scores randomly oriented 2D slices from the reconstruction (Fig. 1B).

**Figure 1:**
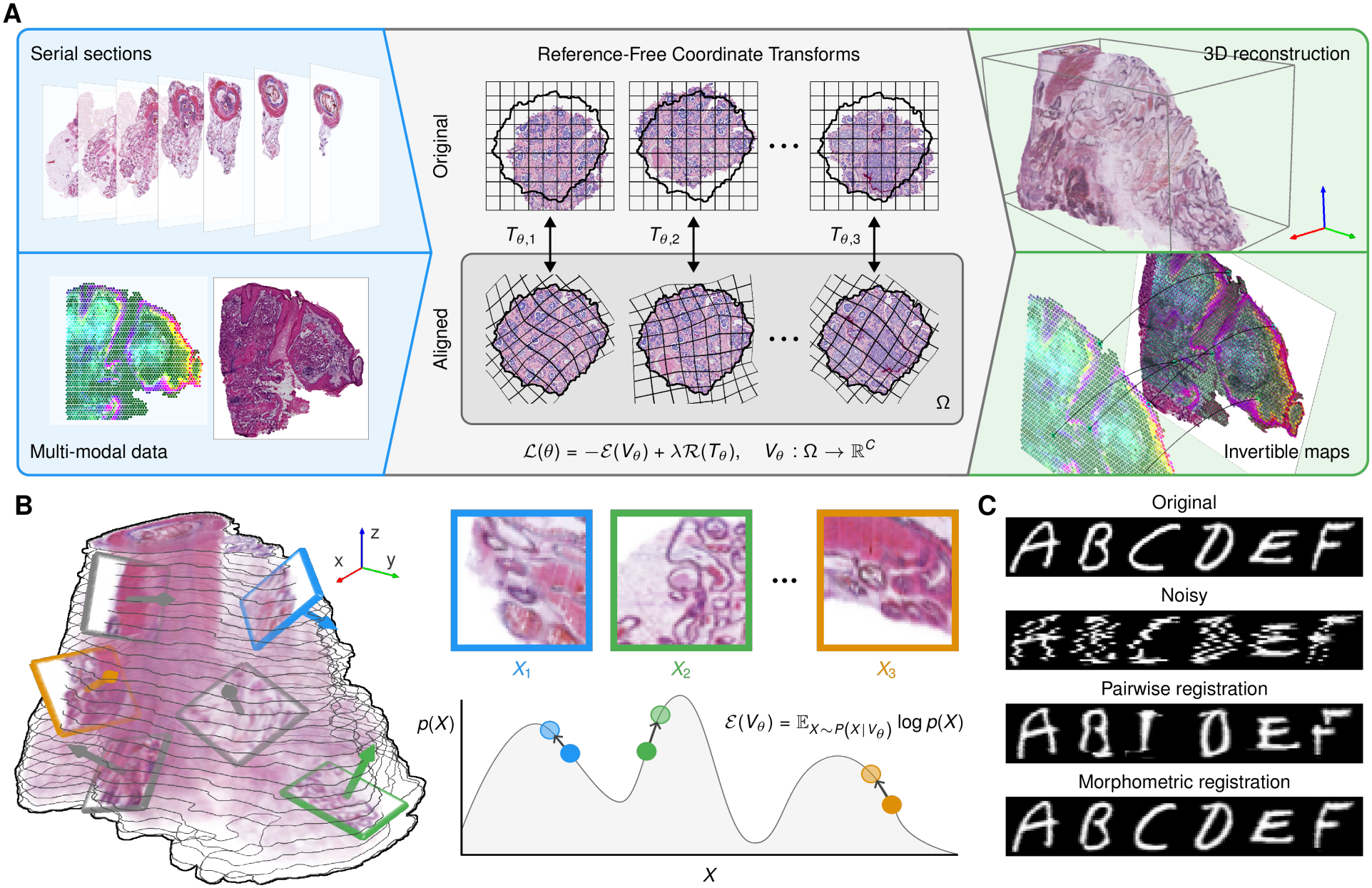
Method overview. **(A)** RFCT learns sectionwise diffeomorphisms that align samples in a common coordinate space, supporting both 3D reconstruction and cross-modal alignment. **(B,C)** Morphometric registration. **(B)** Tomographic likelihood (TL) scoring optimizes the morphological consistency of the reconstruction by evaluating randomly oriented patches using a pre-trained likelihood model of expected anatomy. **(C)** Morphometric registration on EMNIST letters with random rowwise shifts. Pairwise registration objectives straighten curved characters, exemplifying the z-shift problem (e.g., *C* becomes *I*), while morphometric registration correctly reconstructs the original shapes. Results from RFCT with RWC (pairwise) and TL (morphometric) losses.

The TL prior can be trained on the sections being registered, requiring no external reference data. Crucially, morphometric objectives constrain reconstructions to anatomically valid morphologies and offer a principled solution to the z-shift problem without template alignment (Fig. 1C).

To evaluate RFCT, we construct a synthetic dataset with known ground-truth deformations from four public datasets of T1-weighted brain MRIs (Figs. 2A–D). We apply RFCT with a prior trained on the deformed sections and compare against the state-of-the-art reconstruction methods ELD^11^ and VALIS^12^. ELD trains a dataset-specific landmark detector and registers sections to reference landmarks using thin-plate-spline interpolation. VALIS performs serial pairwise registration using a multi-stage pipeline consisting of feature detection, match filtering, and rigid alignment, followed by an optional non-rigid refinement step.

**Figure 2:**
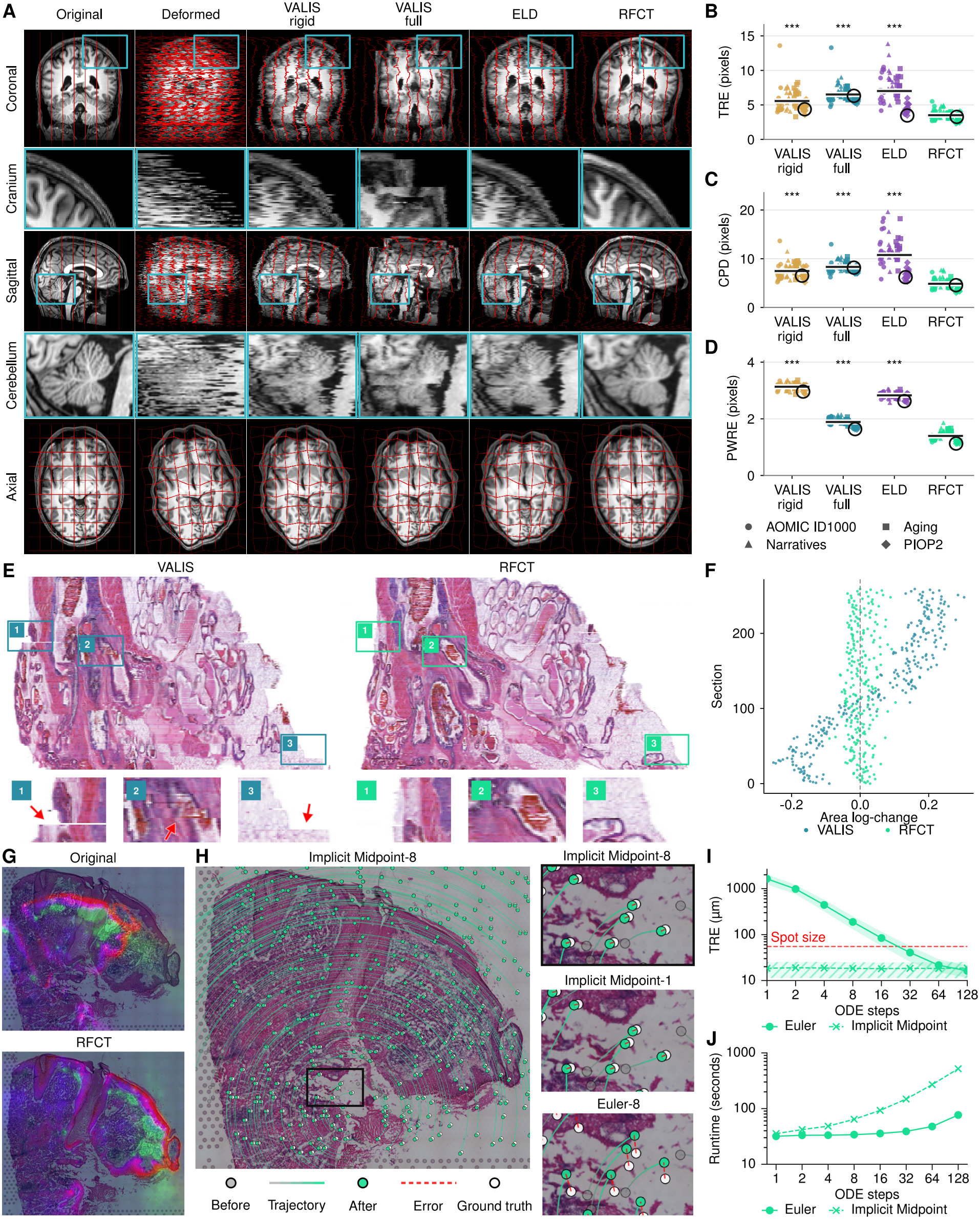
Experiments and performance evaluation. **(A–D)** MRI experiment. **(A)** Illustrative example. Red lines indicate the control point grid (bright: inside tissue; dark: outside tissue). **(B–D)** Quantitative comparison. Observations are subject means. Black lines indicate averages. Circles mark the example in A. Significance levels are based on two-sided paired sign tests against RFCT (***: *p* < 0.001). **(B)** Target registration error (TRE) relative to ground truth. **(C)** Control point drift (CPD) relative to the middle section. **(D)** Pairwise registration error (PWRE) between adjacent sections. **(E,F)** Mouse prostate experiment. **(E)** Reconstructions by VALIS and RFCT. Arrows indicate regions with unnatural lateral offsets. **(F)** Relative change in section area (log scale) across the z-stack. A value of 0 indicates area preservation. **(G–J)** Cross-modal registration experiment. **(G)** H&E and 10x Visium SD overlay (PCA-reduced to RGB) before and after registration. **(H)** Comparison to fiducial-based ground truth (10x Space Ranger). Titles indicate solver and step count. **(I)** TRE versus step count. Points show medians and ribbons interquartile ranges. Dashed red line indicates 10x Visium SD capture-spot diameter. **(J)** Runtime versus step count.

We evaluate the methods based on their ability to align control points arranged in a regular grid in the original tissue volume, forming vertical columns along the z-axis (Methods). Qualitatively, all methods improve alignment over the deformed baseline (Fig. 2A). Overall, RFCT achieves the lowest mean target registration error (TRE; Fig. 2B) and control point drift (CPD; Fig. 2C; paired sign tests, all *p* < 0.001), consistent with less z-shift. Rigid VALIS and ELD exhibit a slightly jagged section-to-section alignment (Fig. 2A, Cranium), quantitatively reflected in higher pairwise registration error (PWRE) between adjacent sections (Fig. 2D). Non-rigid refinement in VALIS reduces mean PWRE from 3.13 to 1.89 pixels while increasing mean TRE from 5.56 to 6.51 pixels, illustrating how improved alignment between adjacent sections can compromise the anatomical fidelity of the reconstruction. In the example shown in Fig. 2A, non-rigid VALIS over-straightens curved features and introduces sharp lateral offsets. In comparison, RFCT produces a smooth alignment without over-straightening, achieving the lowest mean PWRE (*p* < 0.001). Notably, despite its prior being trained only on deformed axial inputs, RFCT restores detailed morphology across sectioning planes, such as the layered structure of the cerebellum (Fig. 2A, Sagittal and Cerebellum). Moreover, whereas VALIS and ELD optimize only for inter-section correspondence, TL scores slices in all orientations, promoting, for example, recovery of the oval gross brain morphology in the input plane (Fig. 2A, Axial).

Next, we evaluate performance on 260 serial H&E sections from a mouse prostate (Figs. 2E,F).^13^ We apply RFCT with a TL prior trained on the input H&E sections and compare against VALIS. Qualitatively, both methods produce anatomically plausible results (Fig. 2E). Nevertheless, similar to the MRI experiment, we identify several regions where VALIS introduces sharp lateral offsets in the reconstructed volume, which are absent in the reconstruction by RFCT (Fig. 2E, red arrows). Additionally, the results from VALIS exhibit a progressive scaling bias indicative of error propagation, while RFCT yields consistent scaling throughout the section stack (Fig. 2F).

Finally, we perform cross-modal registration on a 10x Visium SD dataset of human squamous cell carcinoma (Figs. 2G–J).^14^ We learn a forward map from image to gene expression space and evaluate accuracy by mapping spot coordinates back to image space using the inverse transform (Methods). We compare Euler and implicit midpoint solvers at different step counts, finding that symmetric integrators with a low step count strike an effective balance between accuracy and computational cost (Figs. 2H–J). Using a single implicit midpoint step, RFCT achieves a median TRE of 18.5 μm, approximately one-third of the 10x Visium SD capture-spot diameter (55 μm). These results demonstrate accurate measurement transfer in multi-modal data, here between H&E morphology and spatial transcriptomics.

In summary, we have proposed Reference-Free Coordinate Transforms (RFCT) for 3D reconstruction and cross-modal alignment. Central to our approach is the observation that information about the expected morphology of a 3D reconstruction can be learned from the very sections being registered. While the proposed tomographic likelihood objective assumes approximate local isotropy, the broader framework of morphometric registration accommodates alternative anatomical priors, including those learned from volumetric data. By obviating the need for template alignment, morphometric registration opens a path toward accurate 3D reconstruction across diverse tissues that lack established references.

## 1. Methods

RFCT learns transformations that align sectioned spatial biology experiments in a common 3D coordinate system. Let Ω ⊂ ℝ^3^ denote the common coordinate space and Ω_*xy*_ ⊂ ℝ^2^ its 2D bounding box perpendicular to the sectioning axis. Each section *s* ∈ *S* has position *z*_*s*_ along the sectioning axis and is encoded by an implicit functional representation 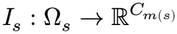, where Ω_*s*_ ⊂ ℝ^2^ is the native spatial domain and *C*_*m*_ the number of channels for modality *m* ∈ *M*. The learned transformations *T*_*θ,s*_ : Ω_*xy*_ → Ω_*s*_ map from the common to the native space. The aligned tissue volume is defined by linearly interpolating the transformed implicit representations:

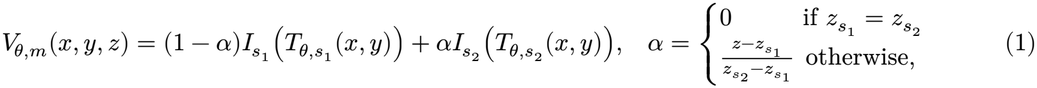

where *s*_1_ and *s*_2_ denote the sections in modality *m* at the nearest sampled positions bracketing *z*.

RFCT minimizes a regularized energy function evaluated on the aligned volumes:

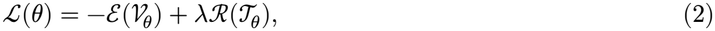

where *V*_*θ*_ = {*V*_*θ,m*_ : *m* ∈ *M*}, *T*_*θ*_ = {*T*_*θ,s*_ : *s* ∈ *S*}, *θ* collects all parameters optimized under *L*, and *λ* is a scaling factor. The functions *ℰ* and *R* represent the data alignment and regularization terms, respectively, and are described further below.

### 1.1. Transformation model

Following prior work on diffeomorphic registration, we model transformations using continuous velocity fields.8,15 Formally, for (*x, y*) ∈ Ω_*xy*_,

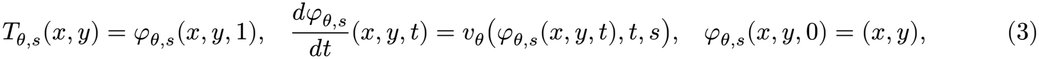

where *v*_*θ*_ denotes the velocity field. The transformation is computed by numerical integration of

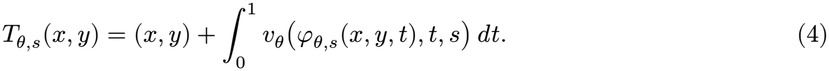

An advantage of this framework is that diffeomorphisms are natively invertible by integrating backward through time, making it possible to map data bidirectionally without interpolation or training separate inverse transforms.

The velocity field *v*_*θ*_ is composed of section-specific additive generators:

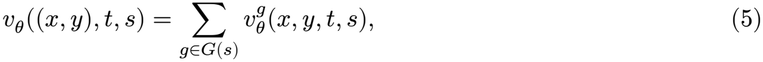

where *G*(*s*) is the set of generators for section *s*. We use three generators—translation t(2), rotation so(2), and a learned neural deformation field:

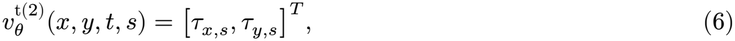

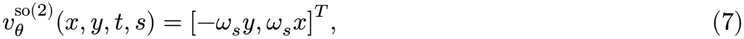

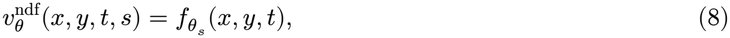

where *τ*_*x,s*_, *τ*_*y,s*_, *ω*_*s*_, *θ*_*s*_ ∈ *θ* are section-wise learnable parameters and 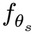 is a residual MLP applied to sinusoidal positional embeddings of the input arguments.

A key feature of the proposed framework is that it allows for flexibly composing generators. For example, setting *G*(*s*) = {t(2), so(2)} restricts the velocity fields to se(2), the semidirect sum of t(2) and so(2), corresponding to rigid transformations.

### 1.2. Random Weighted Correspondence score

The RWC score aligns sections by maximizing feature similarity between distance-weighted section pairs. Let *m*_*i*_ = *m*(*i*) and define the aligned representation at an observed section plane as

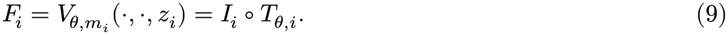

For section pairs (*i, j*) ∈ *S*^2^,

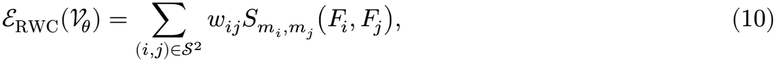

where *w* is a non-negative weight matrix with 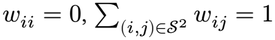, and 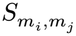 is a symmetric, modality-pair-specific similarity score.

The RWC score can be written as an expectation over section pairs:

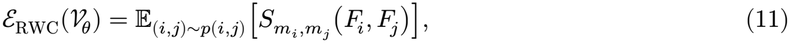

where *p*(*i, j*) = *w*_*ij*_. During optimization, we estimate Equation 11 by sampling *K* distinct section pairs without replacement and applying Horvitz–Thompson corrections to preserve unbiasedness.

The weights *w* prioritize section pairs that are close in *z*-distance, encouraging local alignment while retaining long-range consistency. We use an exponential decay kernel rebalanced via iterative proportional fitting (IPF):

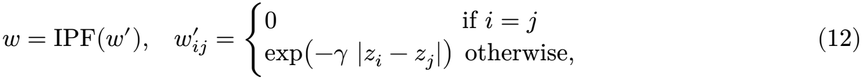

where *γ* > 0 controls the decay rate. IPF normalizes weights to uniform marginals, preventing under-sampling of edge sections.

RFCT supports two score functions: a Gaussian log-probability score and a mutual information (MI) score. For each modality pair, the score operates on *C*_*ij*_ paired comparison channels selected from *F*_*i*_ and *F*_*j*_. Let Ω_*ij*_ ⊂ Ω_*xy*_ denote the jointly valid comparison domain for sections *i* and *j* after transformation. The Gaussian score models paired values as conditionally independent observations with common noise variance *σ*^2^, giving the per-channel log-probability score

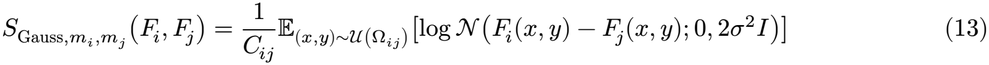

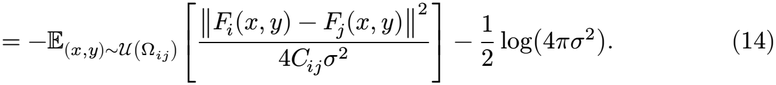

In our experiments, we standardize each channel within its modality and fix *σ* = 0.5.

The MI score measures statistical dependence without assuming a specific intensity relationship, making it suitable for both uni- and multi-modal registration. We estimate the joint intensity distribution for each channel *c* using Parzen window estimation with B-spline interpolation:^16^

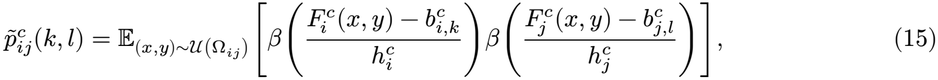

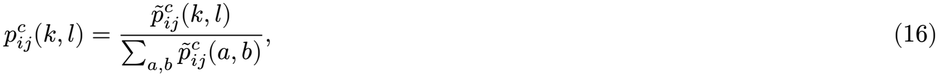

where 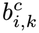 and 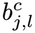 are the bin centers, 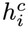 and 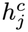 the bin spacing, and *β* the cubic B-spline kernel. Defining the marginals 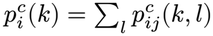 and 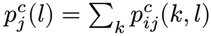, the MI score is given by

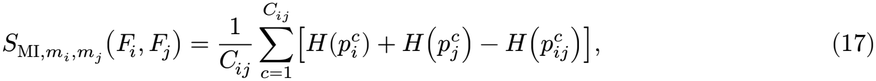

where *H* denotes entropy. In our experiments, we use 64 uniformly spaced bins along each histogram axis.

### 1.3. Tomographic Likelihood score

While RWC works well for section-to-section alignment, it shares the tendency of other pairwise objectives to favor columnar structures.^6^ Therefore, we introduce a morphometric objective that scores the reconstructed volume of a modality using a pre-trained morphology model *p*(*X*):

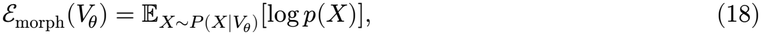

where we have suppressed the modality index on *V*_*θ*_ for brevity and *P* (*X*|*V*_*θ*_) is a sampling distribution over the proposed reconstruction.

A natural choice for *p*(*X*) would be a generative model of 3D tissue structure. However, 3D generative models are challenging to train as they require large datasets of 3D tissue volumes, which are currently scarce. Instead, we use 2D generative models and define *P* (*X*|*V*_*θ*_) as the distribution of 2D slice patches with uniformly random orientation and position extracted from *V*_*θ*_. We refer to this as *tomographic likelihood* (TL) scoring. Assuming approximately isotropic local anatomy, a notable advantage of TL is that the likelihood model *p*(*X*) can be trained on the sections being registered, eliminating the need for external data.

For a fixed evaluation time 0 < *τ* < 1, define

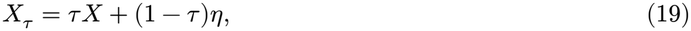

where *X* ∼ *P* (*X* | *V*_*θ*_) and *η* ∼ *N*(0, *I*). Following Equation 18, we define the tomographic likelihood score as

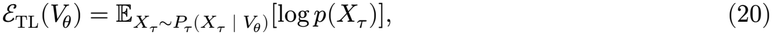

where *P*_*τ*_ denotes the distribution of *X*_*τ*_ according to Equation 19.

To better understand Equation 20, note first that *P*_*τ*_ has a continuous density when *τ* < 1. Under the usual integrability assumptions, the tomographic likelihood score then decomposes as

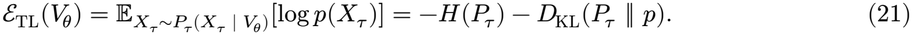

The first term penalizes entropy in the patch distribution, acting as a regularizer favoring simplified structure. The second term penalizes divergence of the patch distribution from the likelihood model, ensuring the reconstruction conforms to expected morphology.

In our experiments, we implement the likelihood model *p*(*X*) as a continuous normalizing flow trained via conditional flow matching.^17,18^ Specifically, we learn a velocity field *u*(*X*_*t*_, *t*) by minimizing

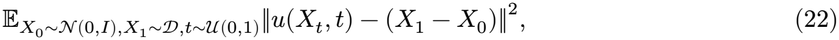

where *D* is the training data distribution and *X*_*t*_ = (1 − *t*)*X*_0_ + *tX*_1_. At optimality, the flow induced by *u* follows the marginal density *p*_*t*_ of *X*_*t*_. Its log-likelihood can be evaluated as:^17^

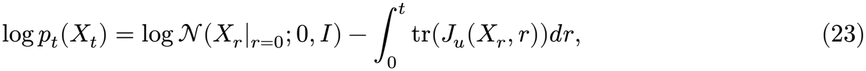

where *X*_*r*_ denotes the characteristic of *u* satisfying *X*_*r*_ |_*r*=*t*_ = *X*_*t*_, and 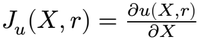. We estimate the trace using Hutchinson’s trace estimator:^19^

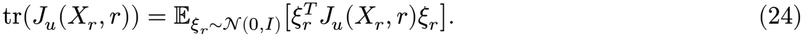

For TL scoring, we select *p*(*X*) = *p*_*τ*_ (*X*), evaluating a noisy marginal analogous to Equation 19.

### 1.4. Regularization

Optimizing non-rigid flows without regularization can lead to implausible transformations that aggressively compress or expand tissue structure. We therefore use volumetric regularization that penalizes deviations from area-preserving transformations. Specifically, letting 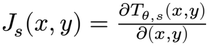:

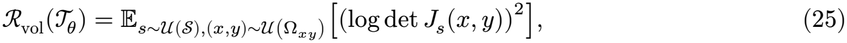

where the squared logarithm penalizes both expansion (det *J*_*s*_ > 1) and compression (det *J*_*s*_ < 1) symmetrically.

A key advantage of our diffeomorphic parameterization is that Equation 25 can be computed efficiently without explicitly forming the Jacobian *J*_*s*_. By Liouville’s theorem, the log-determinant equals the accumulated divergence along the flow:

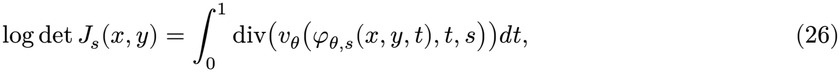

where div(*v*_*θ*_) = tr(*∂v*_*θ*_/*∂*(*x, y*)). We compute Equation 26 by integrating the divergence jointly with the trajectory.

### 1.5. Missing data

The RWC score can be adapted for partial registration by restricting the sampling domain to observed areas. Similarly, the slice sampler for computing the TL score can be limited to defined tissue regions. As an alternative to partial registration, RFCT supports learning an auxiliary inpainting model:

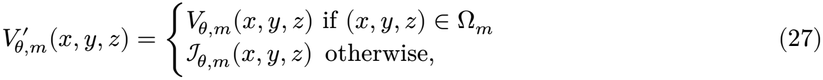

where Ω_*m*_ is the union of observed regions and ℐ_*θ,m*_ a parameterized fallback, such as a learnable voxel or section grid. The inpainting model is compatible with TL and Gaussian RWC scoring.

### 1.6. Brain MRI experiments

We used 60 T1-weighted brain MRIs, 15 each from AOMIC ID1000, Narratives, Neurocognitive Aging, and PIOP2.^20–22^ Volumes were resampled to 1 mm isotropic resolution, cropped to foreground support with a 16 mm margin, and percentile-normalized to [−1, 1]. Axial sections were independently deformed by translations within ±10 pixels, rotations within ±15°, and smooth non-rigid deformations with scales of 0–20 pixels. All methods used the same deformed inputs. Ground-truth control points were constructed from a regular 10 × 10 grid in the original section images.

We used VALIS 1.2.0 to align adjacent MRI sections with Euclidean transformations, using the middle section as the reference. Because initial runs failed on many stacks with too few feature matches or excessive memory use, we used DISK/LightGlue for both matching stages and limited the image size during processing. We evaluated the reconstructions before and after non-rigid refinement. For ELD, we trained a 20-landmark detector per stack at learning rate 10^−4^, comparing neighborhoods of ±3 sections, with native loss-based checkpoint selection and stopping at patience 30 or a maximum of 160 epochs. Registration used unregularized thin-plate splines to the mean landmark configuration. RFCT used rigid RWC–MI for 0.1M steps at 0.1 spatial scale, followed by non-rigid TL for 0.5M steps. The likelihood model was trained on the deformed sections for 0.5M steps and evaluated at *τ* = 0.95. AdamW used weight decay 0.01 and learning rates of 10^−4^ and 10^−5^ for the rigid and non-rigid stages.

Control points outside the tissue volume were excluded from the evaluation. All metrics were computed after correcting for global differences in pose and scale using a similarity (Procrustes) transform. The target registration error (TRE) measures the Euclidean distance between transformed and ground-truth points. The pairwise registration error (PWRE) measures the average distance between corresponding points in adjacent sections. The control point drift (CPD) measures the average distance between each point and its counterpart in the middle section. Two stacks were excluded because of numerical failures during ELD training, leaving 58 subjects for comparison. RFCT was compared with each method on each metric using exact two-sided paired sign tests across subjects.

### 1.7. Mouse prostate H&E experiment

We applied RFCT to 260 serial H&E sections of a mouse prostate dataset.^13^ Images were downsampled by a factor of 40 to approximately match pixel size to section thickness. Color normalization was performed using weighted histogram matching to reduce section-to-section variation by minimizing

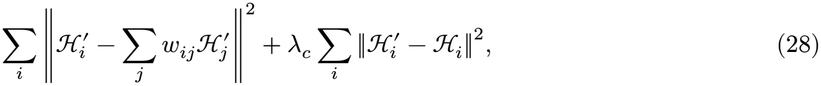

where *H*_*i*_ and 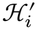 are the original and normalized histograms, respectively, and *λ*_*c*_ = 10^−3^. The weights *w*_*ij*_ were constructed by setting 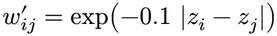, zeroing the diagonal, and row-normalizing.

RFCT followed the same general procedure as in the MRI experiment. Pre-optimization used Gaussian RWC scoring to support inpainting of missing regions in sections 172, 180, and 226. The likelihood model for TL was trained on patches sampled randomly from the color-normalized sections. To improve robustness to truncation boundaries of the tissue volume, we performed data augmentation by sampling a randomly oriented line through each patch and replacing one half-plane by a white background with probability 0.1. To mitigate inference-time distribution shift due to section-to-section variability, we evaluated the likelihood at a lower *τ* = 0.9.

For VALIS, we used the default feature matching to align adjacent prostate sections with Euclidean transformations, again using the middle section as the reference. We evaluated the reconstruction after non-rigid refinement.

### 1.8. Squamous cell carcinoma 10x Visium SD experiment

We aligned gene expression data with the paired H&E image from a 10x Visium SD experiment on a human squamous cell carcinoma dataset.^14^ Gene expression data were preprocessed by filtering for the top 512 genes by total expression, extracting the first 16 PCA components, and rasterizing the result using inverse distance weighting. A synthetic transformation was applied to make the registration problem more challenging. We applied RWC with mutual information scoring to learn a rigid transformation from image to gene expression space. Optimization was performed first at 0.1 spatial scale and then at full resolution, with the learning rate decaying linearly from 10^−2^ to 10^−5^.

To evaluate the invertibility of the learned transformations, we compared Euler and implicit midpoint solvers using step counts from 1 to 128. The implicit midpoint solver finds the next state by solving

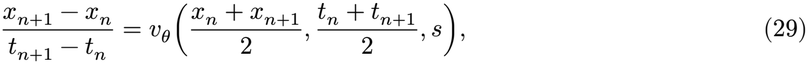

effectively computing velocity at the midpoint between *x*_*n*_ and *x*_*n*+1_, which guarantees invertibility by symmetry. However, solving Equation 29 requires approximate root-finding, which was implemented via Newton–Raphson with a tolerance of 10^−3^ and a maximum of 20 iterations. Accuracy was measured using the Euclidean distance between inverse-mapped spots and the fiducial-based ground-truth positions from 10x Space Ranger.

## 2. Data availability

The cohort MRI data are available on OpenNeuro: AOMIC ID1000 (ds003097) and PIOP2 (ds002790),^20^ Narratives (ds002345),^21^ and Neurocognitive Aging (ds003592).^22^ The mouse prostate H&E and squamous cell carcinoma 10x Visium SD datasets are available from the original publications.^13,14^

## 3. Code availability

We will release the RFCT source code at https://github.com/ludvb/rfct upon peer-reviewed publication.

## 4. Acknowledgments

This work was supported by the Knut and Alice Wallenberg Foundation and the Swedish Research Council. The computations were performed on resources provided by the National Academic Infrastructure for Supercomputing in Sweden (NAISS) at Alvis, partially funded by the Swedish Research Council through grant agreement no. 2022-06725, and by the Sherlock cluster (RRID:SCR_026161) at Stanford University.

